# Discovery of an *in-vivo* active VHL-recruiting STAT6 PROTAC degrader for the treatment of type 2 inflammatory disease

**DOI:** 10.64898/2026.12.05.771224

**Authors:** David Zollman, Jordi Rius, Jordi Bach, Aina Urbina, Alena Kroupova, Jack Robertson, Selma Gulyrtlu, Michael Krummhaar, Gajanan Sathe, Mark McNeil, Paul Eastwood, Montse Erra, Irene Jover, Elisabeth Hennes, Elena Calaf, Robert Soliva, Josep Maria Huerta, Mónica Maldonado, Rosario Cerrato, Miriam Andrés, Elena Calama, Mónica Bravo, Berta Colom, Maria Puigivila, Isabel Pagán, Felix Gil, Juan Luis Trincado, Elena Gómez, Marie-Helene Larraufie, Alessio Ciulli

**Author notes:** These authors contributed equally (David Zollman, Jordi Rius). Correspondence should be addressed to E.G.; M.-H.L.; A.C.

## Abstract

Hundreds of millions of people live with allergic and inflammatory diseases, including atopic dermatitis and asthma, that converge on one intracellular master switch: the transcription factor STAT6. Antibodies blocking the signals feeding this switch must be injected, and STAT6 itself has resisted conventional drugs. Screening for compounds binding anywhere on STAT6, we found a weak one binding in a previously unknown pocket. Guided by co-crystal structures, we converted it into a cooperative bifunctional molecule that recruits the ubiquitin ligase VHL to STAT6 and enhanced the affinity and lifetime of the three-component complex to drive STAT6 degradation. The resulting molecule selectively eliminates STAT6 at nanomolar concentrations in human cells, silences the inflammatory programme it controls, and depletes it in mice after a single dose. Our work illustrates how weak binders at unexploited sites can seed potent degraders by optimizing the ternary complex.

## Introduction

Type 2 immunity underpins a spectrum of chronic inflammatory diseases, including atopic dermatitis, asthma, eosinophilic esophagitis and allergic rhinitis, that collectively affect hundreds of millions of individuals worldwide and represent a major healthcare burden (1, 2). These disorders share a common pathogenic re-program driven by type 2 cytokines, most prominently interleukin-4 (IL-4) and IL-13, and involve coordinated interactions between T helper 2 (Th2) cells, type 2 innate lymphoid cells, eosinophils, mast cells, basophils, B cells, macrophages and epithelial cells (2). The actions of IL-4 and IL-13 are mediated through their receptors, which activate Janus kinases (JAKs) that in turn phosphorylate and activate the transcription factor signal transducer and activator of transcription 6 (STAT6). Activated STAT6 dimerizes, translocates to the nucleus and orchestrates a transcriptional program that promotes Th2 cell differentiation, IgE production, epithelial barrier dysfunction and the chemokine milieu that sustains type 2 inflammation, while reinforcing IL-4 and IL-13 signaling through positive feedback loops (3). As the principal transcriptional effector downstream of IL-4 and IL-13, STAT6 occupies a central and convergent position in the pathogenesis of type 2 inflammatory diseases and, in particular, mediates many of the pathogenic effects of IL-13 in atopic dermatitis (4).

The therapeutic importance of the IL-4/IL-13 and STAT6 axis is well established. Monoclonal antibodies such as dupilumab that targets IL-4Rα, the shared receptor subunit for IL-4 and IL-13, or lebrikizumab and tralokinumab that target IL-13 itself have demonstrated efficacy across multiple type 2 inflammatory diseases, providing strong clinical validation of the pathway (*1*). These biologics, however, require parenteral administration via subcutaneous injection, may lose efficacy over time in a subset of patients, and are generally reserved for patients with moderate-to-severe disease. Small-molecule JAK inhibitors have shown efficacy across type 2 inflammatory indications; however, as they inhibit signalling downstream of numerous cytokine receptors, their use is associated with class-wide safety considerations (*5*). Direct targeting of STAT6 offers an attractive alternative as a more selective approach to pathway inhibition by acting at the convergent transcriptional node of IL-4 and IL-13 signalling, with the potential to combine the efficacy of biologics with the convenience of an oral small molecule and an improved safety profile.

STAT6 has however resisted targeting via conventional drug modalities so far. Like other STAT transcription factors, STAT6 lacks a deep, well-defined pocket in its functional domains and has no enzymatic activity to inhibit. For a long time, the only reported small-molecule inhibitors have been phosphopeptidomimetics, engaging the SH2 phosphotyrosine pocket to disrupt STAT dimerization and activation, with limited selectivity across the STAT family and unfavourable physicochemical properties (*6, 7*). Despite recently reported advances in both SH2 domain and allosteric binders, the protein has been regarded as largely undruggable by occupancy-based pharmacology (*8*).

Targeted protein degradation offers an effective alternative to occupancy-based inhibition, with catalytic and sub-stoichiometric mode of action, ablating all functions of a target protein including scaffolding roles (*9, 10*). Because of their mechanism via a ternary complex inducing neo protein-protein contacts with much less conserved surface regions of the target protein, degraders can achieve remarkable single-target degradation selectivity beyond what can be achieved by inhibitors (*11*–*16*). Moreover, high-affinity binders for the target protein are not a strict requirement because sub-optimal target or E3 engagement can be rescued by cooperativity in the ternary equilibria (*17*–*19*), and the formation of stable, long-lived ternary complexes can drive productive and fast target ubiquitination and degradation (*15, 20*–*22*). These differentiating features of protein degraders open opportunities to tackle targets previously considered “undruggable”, like STAT6, and motivated us to initiate a campaign to develop proteolysis-targeting chimeras (PROTACs). PROTACs are composed of a ligand binding to a ubiquitin E3 ligase, most commonly cereblon (CRBN) or von Hippel-Lindau (VHL), and a ligand binding to a disease-driver protein, joined by a linker (*23*–*25*). Recruitment of the E3 and target in a ternary complex drives target ubiquitination and proteasomal degradation. The modality is now clinically validated, with over 40 PROTAC degraders reported to be in human trials today, and a first PROTAC approved (*26*). This first wave of PROTAC clinical candidates, and indeed most PROTAC degrader probes reported in the literature, overwhelmingly started from high-affinity protein binders (i.e. nanomolar or stronger), most commonly engaging the target at an orthosteric binding site (*27, 28*). By contrast, it remains uncommon for a PROTAC project to begin with the search for a new target binder, rarer still for that binder to be weak, and even rarer for it to engage the target at a non-orthosteric or allosteric site (*29*). We therefore set out to find new ligands as starting points for STAT6 PROTACs, and to leverage our understanding for optimizing the PROTAC ternary complex as a strategy to arrive at potent and selective degraders, as exemplified in previous work from us and others (*18, 30*–*32*).

Here we describe the structure-based discovery and optimisation of an *in vivo*-efficacious VHL-based PROTAC degrader of STAT6. From an unbiased fragment screen, we identified and validated a structurally novel, low-affinity STAT6 binder that occupies a previously undescribed pocket distal from the SH2 binding site and that we found to be only weakly functional in cells. Through iterative biophysics- and crystallography-guided design we optimised this into a low-micromolar affinity binder and showed that it could be conjugated into VHL-recruiting PROTACs that formed cooperative and stable ternary complexes, while initially lacking cellular degradation. Further biophysical and structure-guided design and optimization of the PROTAC ternary complex ultimately yielded VS6-3, a potent, fast and highly selective degrader of STAT6 with efficacy at blocking type 2 inflammatory markers *in vivo*. We show that a structurally characterized, cooperative and kinetically optimised ternary complex can augment the intermediate binary affinity of our small fragment-like starting binder, yielding the required potency and speed of a PROTAC degrader while retaining good physicochemical properties that are a challenge in the context of VHL based PROTACs.

## Results

### Identification of a novel STAT6 binder from a microscale thermophoresis screen

To identify novel STAT6 binders, we ran a microscale thermophoresis (MST) screen using fluorescently labelled (RED-Tris-NTA) STAT6. We screened 1,159 compounds selected from the Almirall library for chemical diversity and favourable physicochemical properties, at a single concentration (100 µM). Primary hits were confirmed in a dose–response MST assay and orthogonally validated by surface plasmon resonance (SPR). ALM-S6A was identified as unique reproducible STAT6 binder, with an apparent equilibrium dissociation constant of 36 µM (SPR K_D_) (Fig. 1A–C). ALM-S6A is a potent oral inhibitor of CDK1, 2 and 9 (*33*), yet represents a chemotype unrelated to any other known STAT6 ligands. Structure-guided optimization therefore pursued elimination of CDK1/2 activity in parallel with improvement of STAT6 binding affinity. The amino-pyrimidine core proved to be essential for STAT6 binding and swapping the sulfone function for a (*S*)-sulfoximine moiety, together with the replacement of the imidazole *N*-isopropyl group with a *N*-methyl group (ALM-S6B1–B3; X = Me, Et, n-Pr, Fig. 1D) was found to abolish CDK1/2 inhibition (Suppl. Table 1) while increasing STAT6 affinity (SPR K_D_ = 2.9, 1.1 and 1.6 µM, respectively).

**Figure 1:**
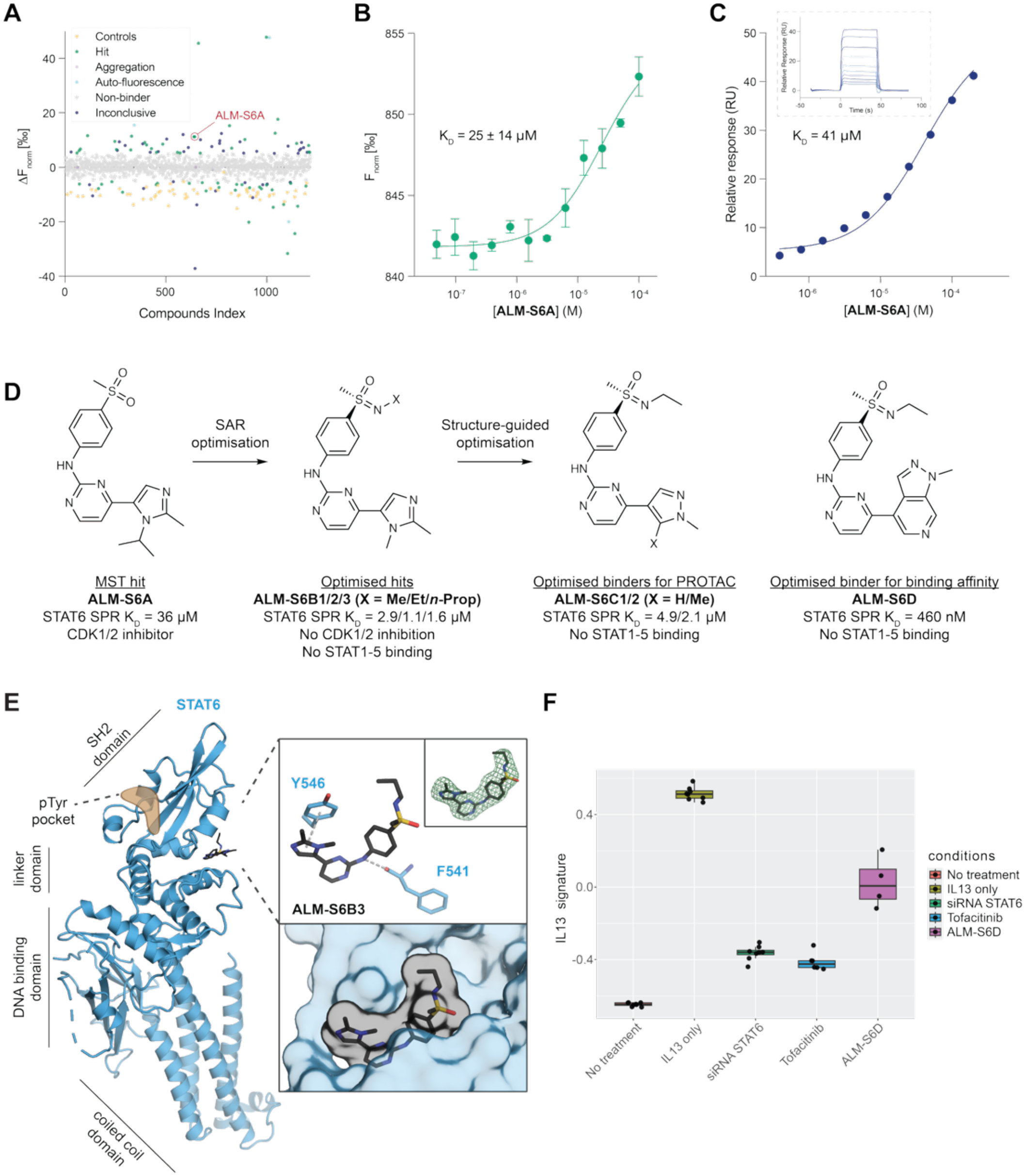
Identification and optimization of a novel allosteric STAT6 binder for degrader design. **(A)** MST screen of 1,159 compounds from the Almirall library at 100 µM against RED-Tris-NTA-labelled STAT6 identified **ALM-S6A** (red circle). **(B)** Dose–response MST assay confirmed binding of **ALM-S6A** to STAT6, with an apparent K_D_ of 25 μM (data points show mean ± SD of 2 technical replicates). **(C)** SPR orthogonally validated **ALM-S6A** binding to STAT6, with an apparent K_D_ of 36 µM (geometric mean of *N* = 3 independent experiments, see details in Suppl. Table 2). Representative experiment shown, with an apparent K_d_ of 41 µM. **(D)** Structures of **ALM-S6A** and optimized analogues (**ALM-S6B/C/D** series). SPR K_D_ values provided are geometric means of independent experiments, see details in Suppl. Table 2. **(E)** 2.9 Å crystal structure of **ALM-S6B3** bound to STAT6, with detailed view of the binding site on the reverse face of the SH2 domain. Polder omit (Fo-Fc) map of ALM-S6B3 contoured to 3 σ is shown as green mesh. The phosphotyrosine (pTyr) binding pocket is highlighted in brown. **(F) ALM-S6D** only partially suppressed the IL-13 gene signature in NHEKs measured by RNA-seq, compared with STAT6 siRNA and tofacitinib (aggregated data from *N* = 4 to 8 technical replicates, 1 donor, see details in Suppl. Table for the transcriptomics data).

To elucidate the ligand binding mode, we solved a 2.9 Å co-crystal structure of the STAT6:ALM-S6B3 complex by soaking the compound into pre-formed crystals of STAT6^H122-T658^ protein (Suppl. Table 3). The structure identified a shallow, previously undescribed, binding pocket on the reverse face of the SH2 domain, sandwiched between the α-helices spanning Pro471–Asn483 and Ser543–Asn553 (Fig. 1E). Ligand binding was anchored by a single hydrogen bond (2.7 Å distance) between the linker amine nitrogen and the backbone carbonyl of Phe541, with the imidazole ring π-stacking against Tyr546 and the sulfoximine alkyl substituents making further hydrophobic contacts with Leu470, Leu550, Tyr616 at the binding site. Notably, this pocket is not conserved and distinct in STAT6 compared to STAT1–5. In particular, Tyr546 — not conserved in other STATs — provide a structural basis for the selectivity of this ligand series (see Suppl. Table 4 for a multiple sequence alignment of all STAT members).

Leveraging these structural insights, we found that the imidazole ring of ALM-S6B series could be converted into pyrazole (ALM-S6C1/C2, K_D_ = 4.9 and 2.1 µM). This solvent-exposed region of the bound ligand provided a modular scaffold for further elaboration into bifunctional molecules through flexible functionalization at the N-methyl pyrazole, with optimal STAT6 binding affinity and markedly improved physicochemical properties compared to the reported SH2-domain binder AK-068 (Suppl. Table 5) (*34*). In addition, the 5-membered aromatic ring could be further optimized into bicyclic pyrazolopyridine to enhance π-stacking with Tyr546, providing the most potent STAT6 binder from this series (ALM-S6D, K_D_ = 460 nM, Fig. 1D). Our optimized ALM-S6 binders showed no measurable binding to STAT1, STAT2, STAT3, STAT4 or STAT5 by SPR (Extended Data Fig. 1 and 2), and no significant activity across a broad panel of protein kinases and potential off-targets (Suppl. Table 1). Consistent with engaging a site distinct from the orthosteric pTyr pocket, the optimized binders were only weakly functional in cells. ALM-S6D produced partial inhibition of IL-13-induced STAT6 phosphorylation in normal human epidermal keratinocytes (NHEKs) measured by capillary immunoassay (JESS; Extended Data Fig. 3), and only partially suppressed the IL-13-induced transcriptional signature in those primary skin cells, in contrast to the near-complete suppression achieved by STAT6 siRNA or the JAK inhibitor tofacitinib (Fig. 1F). This limited intrinsic activity qualified a chemical series of functionally silent binders that we reasoned would offer handles well-suited to develop PROTACs as a strategy where target removal—not occupancy—drives the pharmacology.

### Optimization of ternary complex cooperativity underpins VHL-dependent cellular degradation of STAT6

We next tethered the optimized STAT6 binders ALM-S6C1/2 via the pyrazole exit vector to a diverse set of ligands for the VHL E3 ubiquitin ligase through a range of alkyl linkers of various sizes and rigidity (*11, 35*–*37*). All bifunctional molecules were assessed for their ability to form a cooperative ternary complex by SPR (*15*), as well as their ability to degrade endogenous STAT6 in human primary keratinocytes via TR-FRET dual-antibody protein detection. Most early bifunctional compounds neither formed a ternary complex nor degraded STAT6 to any detectable extent. One linker combination with the VH101 thioether VHL ligand (also commonly referred-to as “VH101 penicillamine”) (*37*), however, yielded VS6-1, a first compound that formed a positively cooperative STAT6·PROTAC·VCB (VHL–Elongin B–Elongin C) ternary complex by SPR (ternary K_D_ = 3.6 µM, cooperativity α = 8.2) (Fig. 2A, C). Despite adequate cell permeability (see Extended Data Fig. 4), VS6-1 still did not degrade STAT6, potentially indicating that the ternary K_D_ needed to be further decreased by further stabilising the ternary complex to lead to efficient STAT6 ubiquitination.

**Figure 2:**
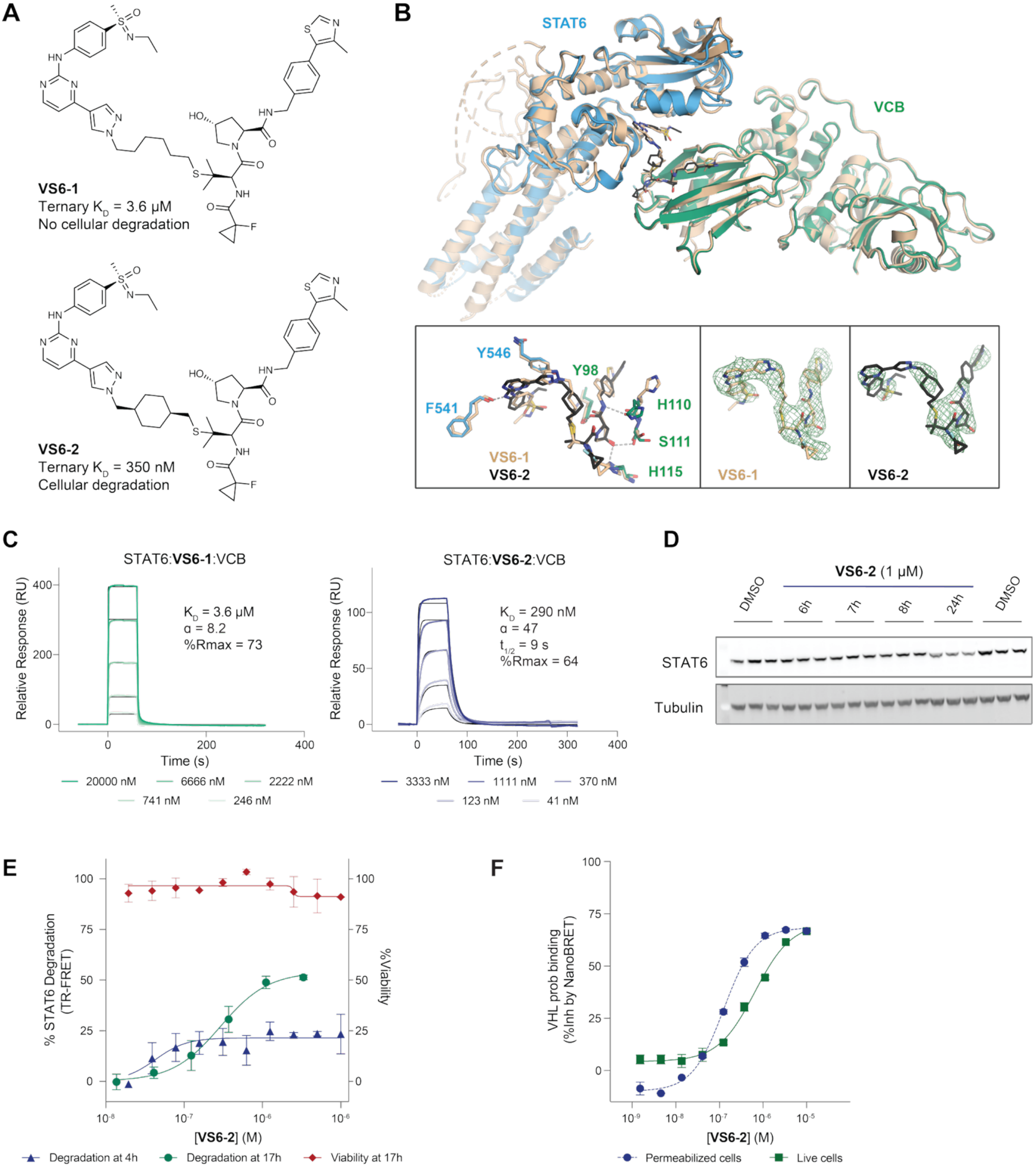
Linker rigidification improves ternary complex cooperativity and stability leading to cellular STAT6 degradation. **(A)** Structure of the first bifunctional degrader recruiting STAT6 to VHL (**VS6-1**) and the first bifunctional degrader leading to STAT6 cellular degradation in a VHL-dependent manner (**VS6-2**). SPR ternary K_D_ values provided are geometric means of 3 independent experiments, see details in Suppl. Table 7. **(B)** Superposition of ternary complex X-ray structures of STAT6·**VS6-1**·VCB (wheat) and STAT6· **VS6-2**·VCB (blue/green) displaying conserved ternary binding orientations (RMSD = 1.650 Å). Inset: detailed view of the **VS6-1** and **VS6-2** PROTAC binding sites displaying side chains of residues involved in interactions and Fo-Fc polder omit maps contoured to 3 σ for **VS6-1** and **VS6-2** (shown as green mesh). **(C)** STAT6-on-chip ternary complex SPR characterization of **VS6-1** and **VS6-2** pre-complexed with VCB (*N*=3, representative traces). **(D)** Time-dependent degradation of endogenous STAT6 by **VS6-2** in NHEKs as measured by WB (*N*=3 biological replicates shown). **(E)** Dose-dependent degradation of endogenous STAT6 by **VS6-2** in NHEKs at 4 h and 17 h as measured by HTRF assay (D_max_ = 53% at 17 h for the representative data shown, arithmetic mean D_max_ = 49% over *N* = 68 biological replicates, see details in Suppl. Table 8) with cell viability ATPlite 1step Luminescence Assay System at 17 h. **(F)** VHL target engagement by NanoBRET assay in live or permeabilised HEK293 cells for compound **VS6-2** (AI = 1.9 for representative data shown, *N* = 2 biological replicates, see details in Suppl. Table 9).

To gain a better understanding of the geometry and structural drivers of cooperativity for this PROTAC series, we solved the STAT6·VS6-1·VCB ternary crystal complex structure to 3.3 Å resolution (Fig. 2B, Suppl. Table 3). Bound VS6-1 could be unambiguously modelled within the Fo-Fc polder omit map density, allowing us to visualise the linker geometry adopted by the PROTAC. We thus attempted to rigidify this cooperative conformation through replacement of the linear alkyl linker by a cis-cyclohexyl moiety that could recapitulate the relative binding mode and distance between STAT6 and VHL binders, yielding PROTAC VS6-2 (Fig. 2A). On solving the STAT6·VS6-2·VCB ternary crystal complex structure at 3.3 Å resolution we confirmed that VS6-2 retained the same binding mode and overall ternary complex geometry as VS6-1 (RMSD = 1.650 Å calculated over 647 Cα atoms across all protein subunits, Fig. 2B and Extended Data Fig. 5) providing a structural template for further optimization. VS6-2 was found to form a more cooperative and more stable ternary complex with 10-fold higher ternary affinity relative to VS6-1 (SPR ternary K_D_ = 347 nM, cooperativity α = 40, ternary complex *t*_1/2_ = 9 s, Fig. 2C). These improved features of the ternary complex allowed observation of a first glimpse of cellular degradation of STAT6 by our PROTACs. Indeed, VS6-2 induced dose- and time-dependent degradation of endogenous STAT6 in primary human keratinocytes (HTRF; D_max_ = 49% at 1 µM after 17 h treatment, Fig. 2E), without affecting cell viability. Target degradation was confirmed orthogonally by western blot (Fig. 2D) and was abrogated by co-treatment with an excess of the free STAT6 binder (ALM-S6D) or the free VHL ligand (VH101), evidencing *bona-fide* PROTAC mechanism of action (Extended Data Fig. 6). Cell-based NanoBRET assay further confirmed that VS6-2 engaged VHL intracellularly and was cell-permeable (availability index = 1.9; Fig. 2F) (*38*). Consistent with the intrinsic intra-STAT family members binding selectivity of the parental STAT6 ligand, VS6-2 did not induce degradation of other STAT family members STAT1,2,3 by western blot following 24 h compound treatment (Extended Data Fig. 7, 1 µM, NHEKs, STAT4 and STAT5 not assessed because of low expression in those conditions).

### Structure-guided optimization delivers VS6-3, a potent and selective STAT6 degrader

A linker optimization campaign aimed at constraining the productive conformation observed in the VS6-2 ternary complex crystal structure revealed an unusually steep structure–activity relationship. Approximately 20 linker variants were evaluated, including aryl, linear and cyclic alkyl, and heteroalkyl motifs. Remarkably, among all the linkers tested, only the cis-cyclohexyl linker of VS6-2 supported measurable STAT6 degradation, consistent with its privileged role in PROTAC (*39*). This narrow tolerance redirected optimization efforts away from the linker and toward modifications of the STAT6- and VHL-binding ligands to optimise binding affinities and fill empty spaces at the ternary complex interface. To lock the bound conformation and as a result enhance engagement with STAT6, a methyl group was incorporated at the pyrazole group, analogous to ALM-S6C2 (Fig. 1D). The VHL ligand was modified by leveraging learnings from Gütschow *et al*. and Wang *et al*., who report that phenyl-ring and benzylic substitution can improve VHL affinity and solubility (*40, 41*). Systematic biophysical characterisation of ternary complex kinetics and cellular degradation of all VS6-series PROTACs reaching substantial degradation (D_max_ > 50%) revealed a threshold relationship between ternary complex lifetime (t½) and degradation potency (DC_50_), with potency broadly tracking t½ (Fig. 3A). Partitioning the series at t½ = 20 s and DC_50_ = 100 nM leaves one quadrant unpopulated: potent degraders with short-lived complexes. All potent degraders (DC_50_ < 100 nM, including VS6-3) formed a long-lived ternary complex (t½ > 20 s). A similar pattern held for ternary complex affinity, with most potent degraders also forming high-affinity (K_D_ < 100 nM) complexes (Extended Data Fig. 8A), whereas no comparable relationship was apparent with cooperativity (α), which was positive across the entire series except one compound (Extended Data Fig. 8B). In neither case did the converse hold, as several PROTACs with long-lived, high-affinity complexes showed DC_50_ > 100 nM, indicating that a thermodynamically and kinetically stable ternary complex is necessary but not sufficient for potent degradation. Factors such as cellular permeability and whether the ternary complex geometry supports productive ubiquitination can become limiting. Together, these findings establish ternary complex stabilisation as the principal optimisation criterion in this series, culminating in the identification of VS6-3. VS6-3 formed a markedly more cooperative and longer-lived ternary complex than its predecessors (SPR ternary K_D_ = 44 nM, cooperativity α = 109, ternary *t*_1/2_ = 39 s, versus a binary STAT6 K_D_ = 4.8 µM, Fig. 3B), and degraded STAT6 in NHEKs with a DC_50_ of 14 nM and maximal degradation of 93% at 17 h (Fig. 4A). The increased ternary complex stability also impacted the degradation kinetics, as VS6-3 achieved up to 84% degradation of STAT6 at 4 h with high potency (DC_50_ = 21 nM) (Fig. 4A). The development of VS6-3 thus illustrates how structure-enabled design to optimize and kinetically stabilize the ternary complex augments sub-optimal binary binding affinities of initial target binder to drive the activity of a rapid and potent degrader.

**Figure 3:**
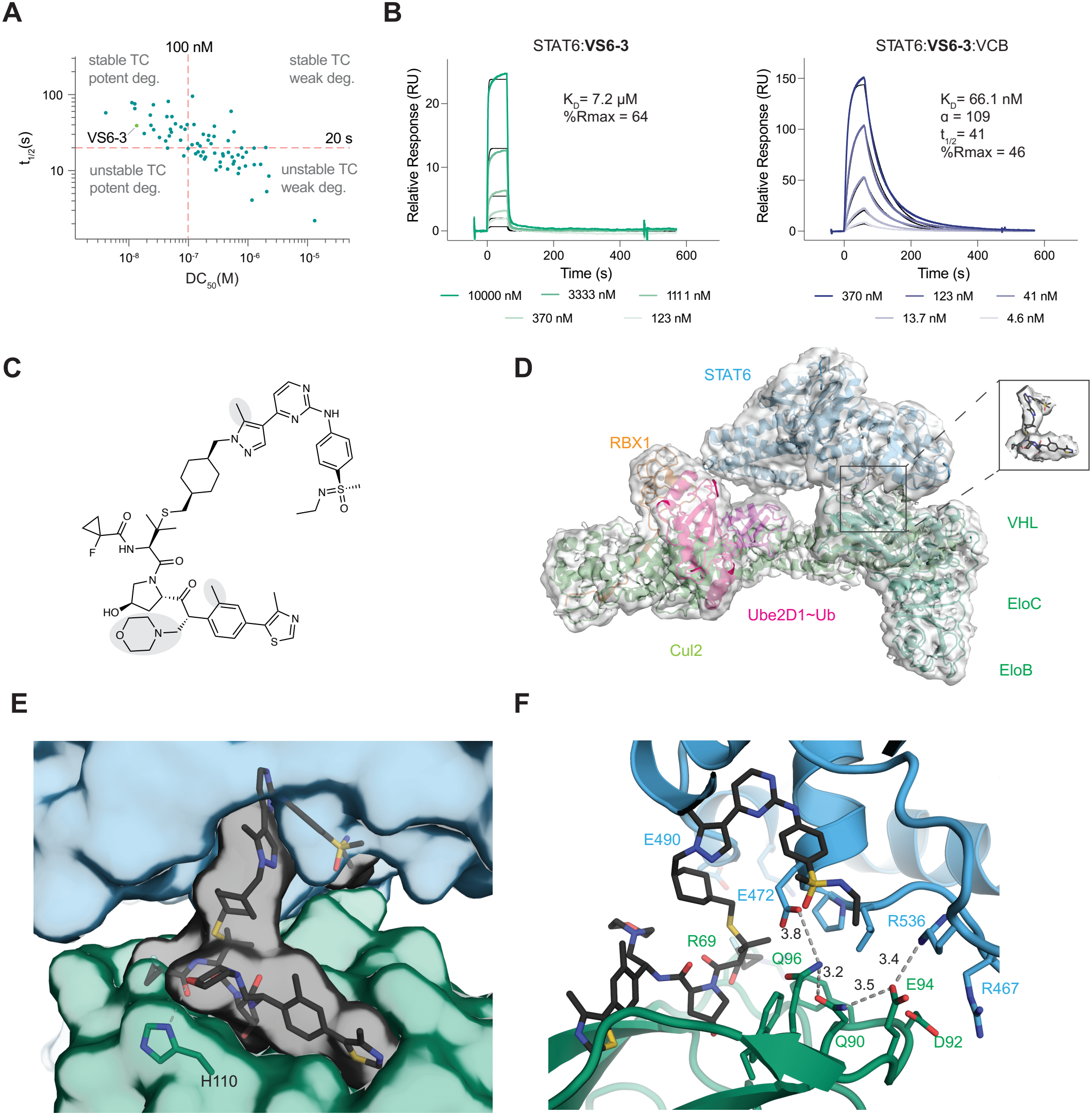
Structure- and SPR-guided optimisation delivers VS6-3 and a defined ubiquitination-complex architecture. **(A)** Across the PROTAC series (N = 71 of 128 compounds with measurable DC_50_; the remaining 57 did not reach D_max_ > 50%), ternary-complex lifetime partitions degradation potency (ternary t½ measured by SPR versus DC_50_ at 17 h measured by TR-FRET in NHEKs, log–log). Red dashed lines mark t½ = 20 s and DC_50_ = 100 nM. **VS6-3** (green): t½ = 39 s, DC_50_ = 14 nM. **(B)** SPR characterization of **VS6-3**: binary STAT6 binding (K_D_ = 4.8 ± 2.2 µM; *N* = 3, representative traces) and the STAT6·**VS6-3**·VCB ternary complex (K_D_ = 44 ± 17 nM; α = 109; *ternary t*_½_ = 39 ± 2 s; *N* = 3, representative traces). Values provided are geometric mean of *N* =3 independent experiments, see Suppl. Table 7. **(C)** Chemical structure of **VS6-3**, with key modifications over **VS6-2** highlighted with light gray circles. **(D)** Cryo-EM model of the STAT6 (blue)·**VS6-3**·ubiquitination complex comprising VCB (dark green), Cul2 (light green), Rbx1 (orange) and Ube2D1 (red)-loaded ubiquitin (purple), overlaid with a locally sharpened coulomb potential map. The map carved around the ligand **VS6-3**, contoured to the same level as the global map, can be seen overlaid with the ligand in the inset. **(E)** Surface representation of VHL (green) and STAT6 (blue) with the ligand (dark grey). The ligand and the VHL His110 coordinating to the **VS6-3** morpholino-group are shown in sticks. **(F)** Detail of the STAT6–VHL interface with STAT6 Arg467, Arg536 and Glu472 contacting VHL Asp92, Glu94 and Gln96 (distances 3–4 Å), as well as STAT6 Glu490 and VHL Arg69 (distance 5 Å, subject to Arg69 flexibility).

**Figure 4:**
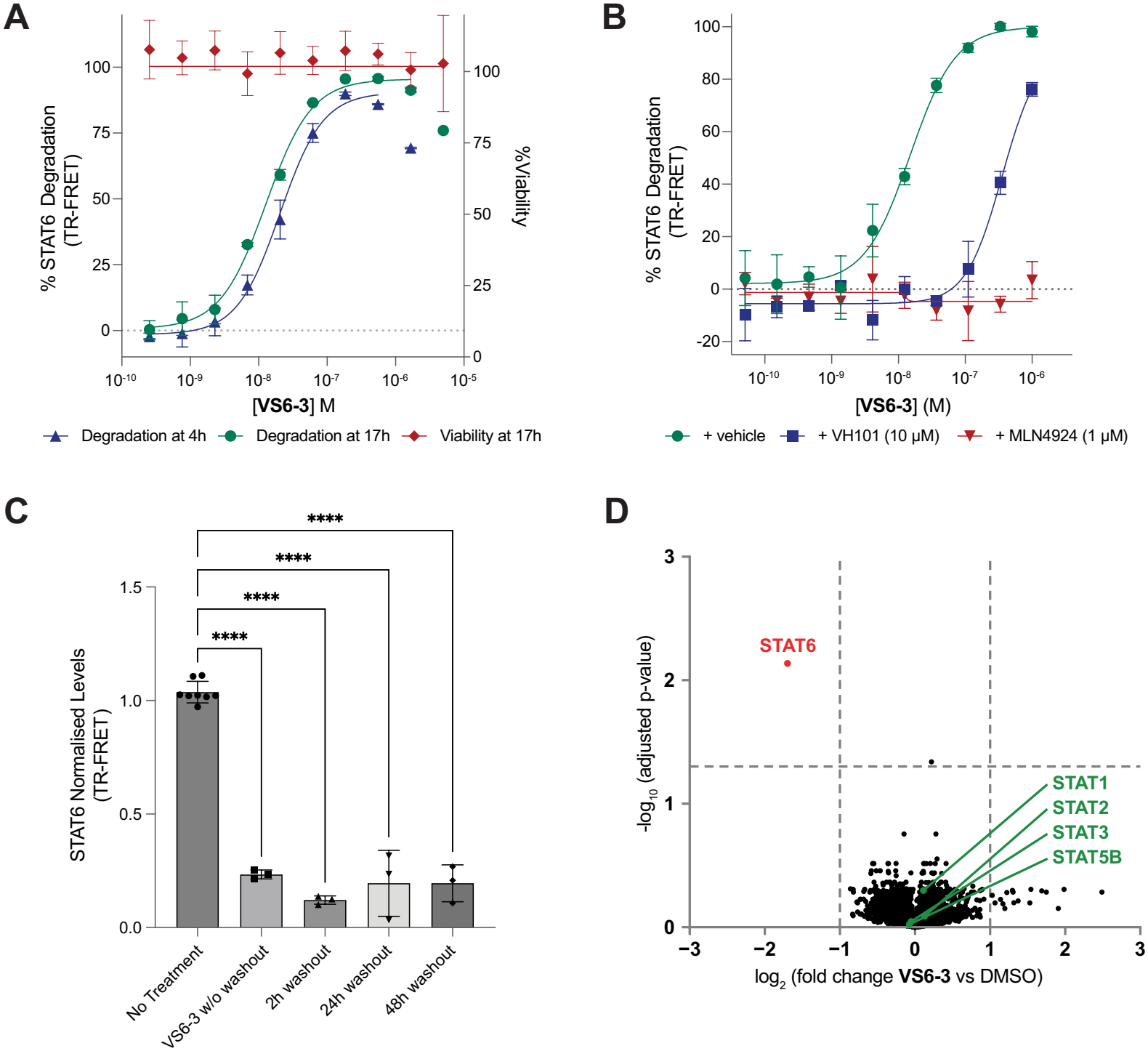
VS6-3 is a bona fide, selective STAT6 degrader. **(A)** Representative dose-dependent degradation of endogenous STAT6 by **VS6-3** in NHEKs at 4 h and 17 h as measured by HTRF assay (GeoMean DC_50_ = 14 nM at 17 h, *N* = 13; GeoMean DC_50_ = 21 nM at 4 h, *N* = 4; Suppl. Table 8) with cell viability ATPlite 1step Luminescence Assay System at 17 h. **(B)** E3-ligase dependence: STAT6 degradation at 17 h by **VS6-3** in NHEKs after pre-treatment with the free VHL ligand VH101 (10 µM) or the neddylation inhibitor MLN4924 (1 µM) for 3 h (Representative data of *N* = 2 biological replicates). **(C)** Washout/durability: STAT6 remains suppressed for up to 48 h after removal of a **VS6-3** pulse (500 nM, 4 h treatment), followed by washout with PBS and excess VH101 (100 μM) in media (normalized STAT6 by TR-FRET; versus no treatment. Normality confirmed with a Shapiro-Wilk test and one-way ANOVA used. *N* = 3 biological replicates represented). **(D)** Global quantitative proteomics in NHEKs (Treatment with 500 nM **VS6-3** versus DMSO for 4 h) shows that STAT6 is selectively depleted (red); whereas STAT1/2/3/5B are unchanged. P values were calculated with a two-sided, unpaired Student’s t-test (equal variance) on log2 intensities, n = 3 per group. Adjusted P values were calculated using the Benjamini–Hochberg procedure across all tested proteins. Proteins were considered significantly changed at |log2 fold change| ≥ 1 and adjusted P < 0.05. STAT6 was the only protein meeting both criteria. See details in Suppl. Table proteomics. **** p < 0.0001.

To gain further structural insights in the context of the fully-assembled whole Cullin-RING ligase (*22, 42*), we determined a cryo-EM structure of the STAT6·VS6-3·VCB–Cul2–Rbx1–E2~Ub complex (Fig. 3D, Suppl. Table 6). We observed interpretable density for the bound PROTAC, and the relative orientation between STAT6 and VHL is overall as observed in the crystal structure. The angle at which STAT6 sits on top of VHL tilts by approx 15.9° (Extended Data Fig. 9). Despite this tilt, the bound conformation of the VS6-3 remains broadly identical to those observed in the cocrystal structures for the earlier compounds, and the main PROTAC-protein contacts are retained. The three chemical modifications of VS6-3 compared to VS6-2 (addition of two methyl groups and of a morpholino group, Fig. 3C) are seen to “fill space” at the protein-protein interface. The two methyl groups likely contribute to lock and stabilise the bound PROTAC conformation, while the morpholino group forms an additional hydrogen bond with His110 of VHL (Fig. 3E). The tilt between STAT6 and VHL now enables formation of novel protein–protein contacts at the interface between STAT6 residues Arg467, Arg536 and Glu472 and VHL residues Asn90, Asp92, Glu94 and Gln96 (Fig. 3F). An additional contact between STAT6 Glu490 and VHL Arg69 could be envisioned based on Cα geometries but cannot be unambiguously assigned based on the coulomb-potential map. In the structure, the ubiquitin-loaded E2 enzyme Ube2D1~Ub adopts an unusual conformation, with ubiquitin sitting on the surface of Cul2 at its Nedd8 binding site (*43*). The large distance between the nearest STAT6 lysine to the active site residue of Ube2D1 (approx. 40 Å, Extended Data Fig. 10A) suggests that the configuration captured at the E2-Ub site of the complex is unlikely to be of a catalytically-competent species and could reflect a trapped pre-ubiquitination state. Notably, the truncated N-terminal domain of STAT6 is predicted to extend into this space (Extended Data Fig. 10B), which may considerably modulate this region of the complex *in cellulo*.

### VS6-3 is a bona fide STAT6 degrader dependent on the VHL–CRL–proteasome pathway

PROTAC mechanism of action validation was carried out through competition studies. In NHEK cells, PROTAC-induced STAT6 degradation was blocked upon pre-treatment with the neddylation inhibitor MLN4924 (1 µM, Fig. 4B), or by competition with excess free VHL inhibitor (VH101, 10 µM) (Fig. 4B). In addition, the cis-hydroxyproline negative-control compound NC-VS6-3, which is unable to recruit VHL, as expected, did not induce STAT6 degradation (Extended Data Fig. 11). Washout experiments following treatment with VS6-3 (500 nM, 4 h) showed that STAT6 protein levels remained below 20% of control vehicle for up to 48 h after compound removal and despite exhaustive washes followed by addition of VH101 in complete keratinocyte media (Fig. 4C). This prolonged pharmacodynamic effect is consistent with the slow STAT6 turnover (half-life measured in human primary immune cells > 40 h) (*44*).

The specificity of VS6-3 was evaluated using complementary cellular assays. VS6-3 treatment did not stabilize the VHL substrate HIF-1α, as assessed by western blot in primary keratinocytes, indicating that the compound does not fully occupy VHL nor inhibit its endogenous E3 ligase function at the low concentrations where it is active as a degrader, consistent with its catalytic, sub-stoichiometric mechanism (Extended Data Fig. 12). VS6-3 also showed no detectable cytotoxicity up to 10 µM (Fig. 4A). Global quantitative proteomics in NHEKs (4 h treatment) confirmed selective depletion of STAT6 across the quantified proteome. P values were calculated with a two-sided, unpaired Student’s t-test (equal variance) on log2 intensities, n = 3 per group. Adjusted P values were calculated using the Benjamini– Hochberg procedure across all tested proteins. Proteins were considered significantly changed at |log2 fold change| ≥ 1 and adjusted P < 0.05. STAT6 was the only protein meeting both criteria, with no measurable depletion of the other detected STAT proteins, consistent with a remarkable intra-STAT family selectivity profile and clean off-target profile (Fig. 4D).

### VS6-3 suppresses type-2 inflammation markers and degrades STAT6 *in vivo*

VS6-3 combines the compact STAT6 ligand ALM-S6C2 with a metabolically optimized VHL-recruiting ligand, resulting in a weakly basic molecule (pKa value = 5.3) with a LogD_7.4_ of 4.6 and a moderate EPSA = 102 Å^2^, suggestive of chameleonic behavior. Consistent with this profile, VS6-3 exhibited acceptable in vitro microsomal clearance in mouse and human liver microsomes (14 and 73 µL/min/mg, respectively, Suppl. Table 10), supporting progression into more complex *in vitro* systems and *in vivo* pharmacodynamic studies.

We next assessed whether VS6-3 could degrade STAT6 in primary immune cells in human blood. Using intracellular STAT6 staining and flow cytometry in whole blood, we quantified STAT6 depletion across major leukocyte subsets. VS6-3 induced near-complete STAT6 degradation in myeloid cells, granulocytes and lymphocytes, with DC_50_ values of 232 nM, 329 nM and 1,280 nM, respectively (Fig. 5A). After correction for human plasma protein binding (PPB = 99.8%), the corresponding unbound DC_50_ values were 5, 7 and 26 nM, respectively, placing the activity of VS6-3 in primary immune cells within the same potency range observed in keratinocytes. Degradation of STAT6 by VS6-3 translated into functional suppression of type 2 inflammatory signalling in disease-relevant primary cells. In NHEKs, VS6-3 potently inhibited the expression of the IL-13-induced STAT6 target genes *SERPINB3, SERPINB4* and *CISH* as measured by qRT-PCR with low nanomolar potency (IC_50_ = 3.6, 1.4 and 1.7 nM, respectively; Fig. 5B), directly linking removal of the transcription factor to suppression of the type-2 transcriptional programme. VS6-3 also produced dose-dependent inhibition of the type 2 inflammatory biomarker TARC following IL-4 stimulation of human PBMC, with high potency (IC_50_ = 2.3 nM, Fig. 5C).

**Figure 5:**
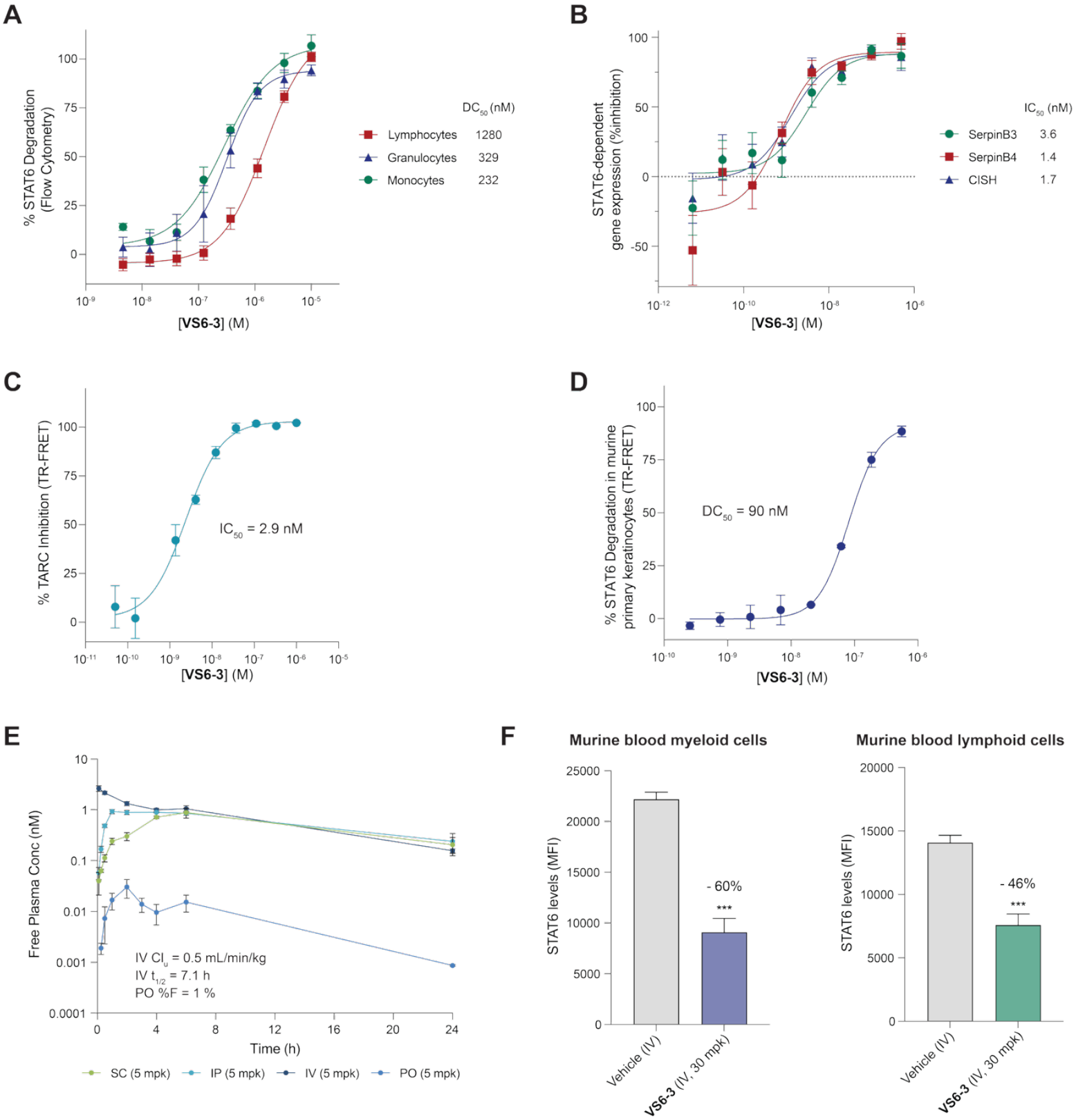
VS6-3 suppresses type-2 markers in primary cells and degrades STAT6 *in vivo*. **(A)** STAT6 degradation by **VS6-3** across human whole-blood leukocyte subsets (intracellular STAT6 staining by flow cytometry); Aggregated data from N=2 donors run in triplicates. GeoMean DC_50_ = 232 nM (monocytes), 329 nM (granulocytes) and 1,280 nM (lymphocytes). **(B) VS6-3** inhibits IL-13-induced STAT6 target-gene expression in NHEKs — SERPINB3, SERPINB4 and CISH (qRT-PCR; aggregated data of *N* = 2 biological replicates run in 6 technical replicates, GeoMean IC_50_ = 3.6, 1.4 and 1.7 nM). **(C)** VS6-3 inhibits TARC release in human PBMCs stimulated with IL-4. (TR-FRET, representative data from N = 4 biological replicates with IC_50_ = 2.9 nM, Geomean IC_50_ = 2.3 nM, SD = 1.6). **(D)** STAT6 degradation by **VS6-3** in murine primary keratinocytes, 17 h treatment (TR-FRET; representative data from *N* = 2 independent experiments with DC_50_ of 90 nM, Geomean DC_50_ = 70 nM). **(E)** Mouse pharmacokinetics of **VS6-3** (free plasma concentration versus time; i.v. clearance 0.5 mL min^−1^ kg^−1^, i.v. t½ = 7.1 h, oral bioavailability = 1%). **(F)** In vivo target engagement: Decrease in STAT6 levels (MFI) in circulating myeloid cells (−60%) and lymphocytes (−46%) 4 h after a single intravenous dose of **VS6-3** (30 mg/kg) in mice. N = 4 animals per treatment group. p < 0.001, t-test versus vehicle group. *** p < 0.001.

Finally, we showed that VS6-3 could degrade STAT6 also in murine primary keratinocytes, with DC_50_ = 70 nM (Fig. 5D). With this *in vitro* data package in hand, we advanced the compound to *in vivo* studies to assess target engagement under physiological conditions. Pharmacokinetic characterization in mice revealed moderate clearance and a limited volume of distribution (Fig. 5E, i.v. 5 mg/kg: clearance 0.5 mL/min/kg, Vss 0.31 L/kg, terminal half-life 7.1 h), as well as limited but still measurable oral bioavailability (bioavailability ≈ 1% at 5 mg/kg). Based on this PK profile, a single intravenous dose of 30 mg/kg was selected for a proof-of-concept pharmacodynamic study in naïve mice. Gratifyingly, VS6-3 reduced STAT6 levels by 60 to 46% in circulating myeloid cells and lymphocytes within 4 h of dosing, as determined by flow cytometry, establishing systemic target engagement in vivo (Fig. 5F)

## Discussion

Here we report the discovery and optimization of VS6-3, to our knowledge the first STAT6 degrader to recruit the VHL E3 ligase. An unbiased fragment library screen identified a weak-to-intermediate affinity ligand (K_D_ = 36 µM) binding at a previously undescribed site, distinct from the orthosteric SH2 phosphotyrosine pocket targeted by all STAT6 ligands reported to date (*6, 7, 45*). From this starting point we chart a rational, stepwise path from binder to degrader: structure- and biophysics-guided optimization of the ligand to single-digit micromolar affinity, followed by optimization of the cooperativity and stability of the ternary complexes formed by the derived PROTACs, to arrive at detectable cellular STAT6 degradation. Our design strategy, guided and validated by ternary complex structures along the way, involved first rigidification of the bound linker, followed by tailored modifications to lock the bound PROTAC conformation while filling otherwise empty spaces at the interface. These modifications iteratively strengthened ternary complex affinity, enhanced its kinetic stability, ultimately optimizing cellular degradation activity. Our lead potent and selective degrader, VS6-3 forms a highly cooperative and long-lived ternary complex (α = 109, *t*_1/2_ = 39 s) despite engaging STAT6 with a K_D_ of only 5 µM in the absence of VHL.

Across the cooperative compound series, a long-lived high-affinity ternary complex was necessary, albeit not sufficient, for potent cellular degradation. This trend is consistent with findings and retrospective analyses reported previously by us and others (*15, 21, 46*–*50*); here it is applied prospectively and systematically as an optimization parameter. Our work reinforces an emerging concept in PROTAC design: for weak or hard-to-drug targets, positive cooperativity and optimizing for ternary complex affinity and stability is necessary to compensate for, and ultimately outweigh, the limited target engagement that is afforded by the starting ligand. The discovery of VS6-3 thus illustrates that low-affinity, functionally silent, allosteric ligands identified by unbiased biophysical screening can serve as viable starting points for potent degraders. Such decoupling of the efficacy of the bifunctional molecule from the binary binding affinities of its constituent parts is anticipated to translate broadly across other proximity-induced modalities beyond PROTACs, such as Regulated Induced Proximity Targeting Chimeras (RIPTACs) and Transcriptional Chemical Inducers of Proximity (TCIPs) among others, that benefit from or even require cooperative ternary complexes (*51*–*54*).

Since we began our drug discovery programme in 2021, various teams have disclosed PROTAC degraders against STAT6, including the clinical-stage degrader KT-621 (Kymera Therapeutics) and the chemical probe AK-1690 (University of Michigan) (*55, 56*). NX-3911 from Nurix Therapeutics, licensed to Sanofi, entered phase 1 as SAR448272 before development was discontinued in November 2026 (*57*). All recruit the CRBN E3 ligase, a strategy that has attained high oral bioavailability (*58*), but one associated with well-documented teratogenic risks arising from undesired degradation of neo-substrate proteins such as SALL4, p63 and PLZF/ZBTB16, among others (*59*–*62*). Degrading STAT6 through the mechanistically distinct VHL ligase therefore provides an important orthogonal strategy, with a safety and activity profile potentially better aligned with chronic indications such as atopic dermatitis, where exceptionally high safety margins and broad coverage are required, and where a substantial proportion of patients are paediatric. In a first step towards this goal, we achieved VS6-3 as a potent, highly selective, bona fide PROTAC degrader of STAT6 in cellular models and in mice following intravenous administration.

We establish systemic target engagement in healthy mice through a single pharmacodynamic readout: STAT6 protein level in blood. Assessing efficacy endpoints in a disease model is the next step. As is common for VHL bifunctional degraders, VS6-3 has higher molecular weight and more H-bond donors than CRBN-based PROTACs, with correspondingly lower oral bioavailability (F ≈ 1%) (*63*). We therefore establish an intravenous proof of concept, with improving oral exposure the obvious next goal. Nonetheless, VS6-3 provides a VHL-based STAT6 degrader with cellular and in vivo activity that we anticipate will be of broad utility to the biomedical research community, and a starting point for preclinical development of STAT6 degraders with a profile suited to chronic treatment of type 2 inflammatory diseases such as atopic dermatitis.

## Acknowledgements

We acknowledge the technical and research staff of the Ciulli Laboratories at the University of Dundee’s CeTPD for the set-up and upkeep of chemistry, tissue culture, protein expression and purification, biophysics and structural biology facilities and infrastructure. We thank Dr. Abdel Atrih from the University of Dundee’s FingerPrints Proteomics facility for support with MS-based proteomics data acquisition; R. Sundaramoorthy for access and support with Dundee’s School of Life Sciences in-house Cryo-EM Facility; P. da Fonseca and E. Morris (University of Glasgow) for microscopy support at eBIC. We acknowledge Diamond for access and support of the cryo-EM facilities at the UK national electron Bio-imaging Centre (eBIC), proposal bi37630-3, funded by the Wellcome Trust, MRC, and BBSRC. We acknowledge Diamond Light Source, UK (proposals mx26793 and mx35324) for provision of synchrotron radiation facilities, and we would like to thank the staff of MX beamline I04 and I24 for assistance and support with MX data collection. We would also like to thank Alfredo González, Sonia Espinosa, Yolanda Carranza, Laura Estrella, Juan Navarro, Manuel de Luca and Victor Buzon from Almirall for assistance and support with the chemistry synthesis, ADME and biophysical data generation. We would like to thank for protein production Dr. Kevin Schall and for the Biophysics part Dr. Moran Jerabek-Willemsen and Dr. Annika Niedner-Boblenz from Crelux, a WuXi AppTech company. This paper was typeset with the bioRxiv word template by @Chrelli: www.github.com/chrelli/bioRxiv-word-template

## Data availability

X-ray crystallography data generated in this study have been deposited in the Protein Data Bank (PDB) under accession codes: pdb_000050pn (STAT6-ALM-S6B3), pdb_000050pp (STAT6-VS6-1-VCB), pdb_000050pq (STAT6-VS6-2-VCB). Cryo-EM density maps (globally refined map, composite map and locally sharpened map) were deposited in the Electron Microscopy Data Bank (EMDB) under accession code EMD-101017 and the atomic model was deposited in the PDB under accession code pdb_000051BS.

