## Supporting Information for "Discovery of an *in-vivo* active VHL-recruiting STAT6 PROTAC degrader for the treatment of type 2 inflammatory disease"

[&] These authors contributed equally.
* Correspondence: elena.gomez@almirall.com; marie-helene.larraufie@almirall.com; a.ciulli@dundee.ac.uk

### Supplementary Tables

**Supplementary Table 1:** Kinase selectivity of **ALM-S6B1** and **ALM-S6C1** at 1 µM.

| Kinase | Remaining activity (%) after ALM-S6B1 treatment |
| --- | --- |
| Abl(h) | 102 |
| ALK(h) | 102 |
| AMPKα1(h) | 107 |
| ASK1(h) | 97 |
| Aurora-A(h) | 97 |
| CaMKI(h) | 105 |
| CDK1/cyclinB(h) | 92 |
| CDK2/cyclinA(h) | 102 |
| CDK6/cyclinD3(h) | 99 |
| CDK7/cyclinH/MAT1(h) | 87 |
| CDK9/cyclin T1(h) | 84 |
| CHK1(h) | 86 |
| CK1γ1(h) | 113 |
| CK2α2(h) | 73 |
| c-RAF(h) | 114 |
| DRAK1(h) | 95 |
| eEF-2K(h) | 116 |
| EGFR(h) | 108 |
| EphA5(h) | 98 |
| EphB4(h) | 95 |
| Fyn(h) | 90 |
| GSK3β(h) | 40 |
| IGF-1R(h) | 134 |
| IKKα(h) | 77 |
| IRAK4(h) | 100 |
| JAK2(h) | 76 |
| KDR(h) | 91 |
| LOK(h) | 112 |
| Lyn(h) | 101 |
| MAPKAP-K2(h) | 115 |
| MEK1(h) | 90 |
| MLK1(h) | 85 |
| Mnk2(h) | 97 |

| | |
| --- | --- |
| MSK2(h) | 102 |
| MST1(h) | 84 |
| mTOR(h) | 102 |
| NEK2(h) | 91 |
| p70S6K(h) | 99 |
| PAK2(h) | 96 |
| PDGFRβ(h) | 105 |
| Pim-1(h) | 92 |
| PKA(h) | 127 |
| PKBα(h) | 88 |
| PKCα(h) | 105 |
| PKCθ(h) | 94 |
| PKG1α(h) | 97 |
| Plk3(h) | 84 |
| PRAK(h) | 123 |
| ROCK-I(h) | 101 |
| Rse(h) | 100 |
| Rsk1(h) | 82 |
| SAPK2a(h) | 91 |
| SRPK1(h) | 102 |
| TAK1(h) | 83 |
| PI3 Kinase (p110b/p85a)(h) | 101 |
| PI3 Kinase (p120g)(h) | 98 |
| PI3 Kinase (p110d/p85a)(h) | 78 |
| PI3 Kinase (p110a/p85a)(h) | 94 |

| Kinase | Remaining activity (%) after ALM-S6C1 treatment |
| --- | --- |
| Abl(h) | 91 |
| ALK(h) | 95 |
| AMPKα1(h) | 104 |
| ASK1(h) | 98 |
| Aurora-A(h) | 33 |
| CaMKI(h) | 99 |
| CDK1/cyclinB(h) | 52 |

| | |
|---|---|
| CDK2/cyclinA(h) | 36 |
| CDK6/cyclinD3(h) | 93 |
| CDK7/cyclinH/MAT1(h) | 73 |
| CDK9/cyclin T1(h) | 65 |
| CHK1(h) | 74 |
| CK1γ1(h) | 94 |
| CK2α2(h) | 72 |
| c-RAF(h) | 104 |
| DRAK1(h) | 79 |
| eEF-2K(h) | 94 |
| EGFR(h) | 97 |
| EphA5(h) | 99 |
| EphB4(h) | 93 |
| Fyn(h) | 79 |
| GSK3β(h) | 70 |
| IGF-1R(h) | 103 |
| IKKα(h) | 75 |
| IRAK4(h) | 97 |
| JAK1(h) | 76 |
| JAK2(h) | 85 |
| JAK3(h) | 72 |
| KDR(h) | 76 |
| LOK(h) | 84 |
| Lyn(h) | 95 |
| MAPKAP-K2(h) | 96 |
| MEK1(h) | 97 |
| MLK1(h) | 80 |
| Mnk2(h) | 80 |
| MSK2(h) | 93 |
| MST1(h) | 97 |
| mTOR(h) | 85 |
| NEK2(h) | 108 |
| p70S6K(h) | 101 |
| PAK2(h) | 92 |
| PDGFRβ(h) | 89 |
| Pim-1(h) | 100 |
| PKA(h) | 95 |
| PKBα(h) | 103 |

| | |
|---|---|
| PKCα(h) | 89 |
| PKCθ(h) | 78 |
| PKG1α(h) | 109 |
| Plk3(h) | 100 |
| PRAK(h) | 100 |
| ROCK-I(h) | 104 |
| Rse(h) | 95 |
| Rsk1(h) | 83 |
| SAPK2a(h) | 98 |
| SRPK1(h) | 95 |
| TAK1(h) | 91 |
| PI3 Kinase (p110b/p85a)(h) | 96 |
| PI3 Kinase (p120g)(h) | 80 |
| PI3 Kinase (p110d/p85a)(h) | 89 |
| PI3 Kinase (p110a/p85a)(h) | 100 |

**Supplementary Table 2:** Binding of ALM-S6A, ALM-S6B1, ALM-S6B2, ALM-S6B3, ALM-S6C1, ALM-S6C2, and ALM-S6D to STAT6 by SPR.

| Compound | No. of replicates (N) | Geometric mean $K_D$ (M) | Geometric SD (GSD) |
|---|---|---|---|
| ALM-S6A | 3 | 3.6E-05 | 1.1 |
| ALM-S6B1 | 17 | 2.9E-06 | 1.4 |
| ALM-S6B2 | 25 | 1.1E-06 | 1.4 |
| ALM-S6B3 | 2 | 1.6E-06 | 1.2 |
| ALM-S6C1 | 2 | 4.9E-06 | 1.5 |
| ALM-S6C2 | 1 | 2.1E-06 | N/A |
| ALM-S6D | 6 | 4.6E-07 | 1.5 |

**Supplementary Table 3:** X-ray data collection and refinement statistics.

| | STAT6:**ALM-S6B3** | STAT6:**VS6-1**:VCB | STAT6:**VS6-2**:VCB |
|---|---|---|---|
| **PDB ID** | 50PN | 50PP | 50PQ |
| **Data collection** | | | |
| Space group | $C121$ | $P2_12_12$ | $P2_12_12$ |
| Cell dimensions | | | |
| $a$, $b$, $c$ (Å) | 341.49 63.96 169.22 | 123.52 246.47 47.67 | 123.79 243.32 47.90 |
| $\alpha$, $\beta$, $\gamma$ (°) | 90.00 117.26 90.00 | 90.00 90.00 90.00 | 90.00 90.00 90.00 |
| Resolution (Å) | 145.13-2.85 (2.90-2.85) | 123.24-3.26 (3.67-3.26) | 121.66-3.34 (3.40-3.34) |
| $R_{meas}$ | 0.191 (1.975) | 0.815 (3.706) | 0.417 (7.147) |
| $I / \sigma I$ | 8.7 (1.4) | 5.9 (1.7) | 5.6 (0.4) |
| Completeness (%) | 99.9 (100.0) | 88.8 (61.7) | 99.9 (99.4) |
| Redundancy | 5.8 (5.9) | 8.1 (7.3) | 13.4 (13.3) |
| **Refinement** | | | |
| Resolution (Å) | 88.48-2.85 | 87.24-3.26 | 86.77-3.34 |
| No. reflections | 75928 | 13316 | 19997 |
| $R_{\text{work}}$ / $R_{\text{free}}$ | 0.2202/0.2573 | 0.2462/0.3067 | 0.3283/0.3785 |
| No. atoms | | | |
| Protein | 14591 | 5324 | 4779 |
| Ligand/ion | 154 | 66 | 71 |
| Water | 99 | 27 | 20 |
| *B*-factors | | | |
| Protein | 75.84 | 71.90 | 111.01 |
| Ligand/ion | 79.08 | 64.78 | 94.23 |
| Water | 55.74 | 27.53 | 57.78 |
| R.m.s. deviations | | | |
| Bond lengths (Å) | 0.005 | 0.004 | 0.002 |
| Bond angles (°) | 0.81 | 0.70 | 0.48 |

Each dataset was collected from a single crystal. Values in parentheses are for the highest-resolution shell.

**Supplementary Table 4**: MSA of all human STATs highlighting that only STAT6 features an aromatic group capable of pi-pi-stacking (Tyr546) on that spot

SH2-domain βD strand / EF loop (column aligned on STAT6 Tyr546)

| | | ▼ |
|---|---|---|
| STAT1 | 577–595 | CIMGFISKE**R**ERALLKDQQ |
| STAT2 | 576–594 | RIMGFVSRS**Q**ERRLLKKTM |
| STAT3 | 584–602 | YIMGFISKE**R**ERAILSTKP |
| STAT4 | 573–591 | YVMGFVSKE**K**ERLLLKDKM |
| STAT5A | 593–611 | AILGFVNKQ**Q**AHDLLINKP |
| STAT5B | 593–611 | AILGFVNKQ**Q**AHDLLINKP |
| **STAT6** | 537–555 | **LIIGFISKQYVTSLLLNEP** |

**Supplementary Table 5:** Physicochemical properties of **ALM-S6C2** and the reported SH2-domain binder AK-068.

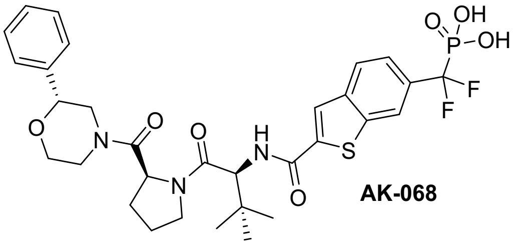


**AK-068**

| **Compound** | **ALM-S6C2** | **AK-068** |
| --- | --- | --- |
| **MW** | 370.47 | 663.67 |
| **HBD** | 3 | 17 |
| **HBA** | 5 | 7 |
| **Rings** | 3 | 5 |
| **tPSA** | 93.44 | 174.52 |
| **$logD_{7.4}$** | 2.26 | 0.97 |

**Supplementary Table 6:** Cryo-EM data collection and refinement statistics.

| | $_{N8}CRL2^{VCB}$:**VS6-3**:STAT6:Ube2D1~Ub |
|---|---|
| **Data collection** | |
| Microscope | Thermo Fisher Scientific Titan Krios Falcon 4i |
| Voltage | 300 kV |
| Energy filter (slit width, eV) | Selectris X (10) |
| Acquisition Software | EPU v 3.8 |
| Magnification | 215,000 |
| Defocus Range (µm) | -1.2 - -2.7 |
| Pixel size (Å/pix) | 0.573 |
| Electron exposure ($e^-/Å^2$) | 70 |
| Number of micrographs | 23,165 |
| Initial no. of particles | 1,546,128 |
| Final no of particles | 94,486 |
| Map symmetry | C1 |
| Map resolution<br>(FSC threshold 0.143) | 3.35 |
| **Model composition** | |
| Protein residues | 1731 |
| Ligands | 1 |
| Zn | 3 |
| **Model refinement** | |
| Refinement package | Phenix.real_space_refine |
| Resolution cutoff | 3.35 |
| Model-Map CC (Sharpened Map) | 0.8320 |
| Model-Map CC (unsharpened Map) | 0.7917 |
| *B*-factors ($Å^2$) | |
| Protein | 152.28 |
| Ligand/ion | 122.44 |
| Clashscore | 6.45 |
| Ramachandran-normality (%) | |
| Favoured | 95.31 |
| Allowed | 4.69 |
| Disfavoured | 0.00 |
| R.m.s. deviations | |
| Bond lengths (Å) | 0.007 |
| Bond angles (°) | 0.598 |

**Supplementary Table 7:** Binary and ternary binding kinetics measured by STAT6-on-chip SPR.

| **STAT6-on-chip - Binary** | | **VS6-1 (N=3)** | **VS6-2 (N=3)** | **VS6-3 (N=3)** |
| --- | --- | --- | --- | --- |
| | $K_D$ (μM)* | 28.8 ×/÷ 1.2 | 13.3 ×/÷ 1.4 | 4.2 ×/÷ 2.0 |
| | $t_{1/2}$ (s)* | n.d. | 1.1 ×/÷ 1.3 | 2.0 ×/÷ 1.2 |
| | $k_a$ [($M^{-1}$ $s^{-1}$) × $10^4$]* | 2.2 ×/÷ 2.8 | 4.65 ×/÷ 1.8 | 8.16 ×/÷ 2.1 |
| | $k_d$ ($s^{-1}$)* | 0.64 ×/÷ 2.3 | 0.62 ×/÷ 1.3 | 0.34 ×/÷ 1.2 |
| | Binding capacity (%)[#] | 85.7 ± 15 | 96.4 ± 8.6 | 60.6 ± 7.8 |
| | Kinetics $Chi^2$ ($RU^2$) | 0.26 – 2.21 | 0.91 – 1.39 | 0.18 – 0.14 |
| | U-value | 43 – 56 | 12 – 20 | 12 – 20 |

| **STAT6-on-chip - Ternary** | | **VS6-1 (N=3)** | **VS6-2 (N=3)** | **VS6-3 (N=3)** |
| --- | --- | --- | --- | --- |
| | $K_D$ (nM)* | 3564.9 ×/÷ 1.1 | 316 ×/÷ 1.7 | 40.5 ×/÷ 1.6 |
| | $t_{1/2}$ (s)* | n.d. | 8.9 ×/÷ 1.0 | 38.6 ×/÷ 1.1 |
| | Cooperativity (α)[$] | 8.2 | 42.1 ×/÷ 1.2 | 102.8 ×/÷ 1.3 |
| | $k_a$ [($M^{-1}$ $s^{-1}$) × $10^5$]* | 1.8 ×/÷ 1.1 | 2.47 ×/÷ 1.8 | 4.4 ×/÷ 1.7 |
| | $k_d$ ($s^{-1}$)* | 0.64 ×/÷ 1.1 | 0.08 ×/÷ 1.0 | 0.02 ×/÷ 1.1 |
| | Binding capacity (%)[#] | 55.7 ± 14.7 | 63.4 ± 1.4 | 55.7 ± 9.1 |
| | Kinetics $Chi^2$ ($RU^2$) | 6.1 – 8.5 | 1.5 – 4.8 | 3.2 – 20.4 |
| | U-value | 12 – 15 | 3 | 2 – 3 |

Values are derived from multi-cycle kinetic experiments and 1:1 binding model fitting, from repeats (N) specified in brackets. * Values reported as geometric mean ×/÷ geometric standard deviation. [$] Cooperativity ($\alpha = K_D$ binary/$K_D$ ternary) was calculated from binary and ternary experiments run in parallel on the same day, and is reported as geometric mean ×/÷ geometric standard deviation of the per-experiment $\alpha$ values. For compound **VS6-1**, parallel measurements were not available, and $\alpha$ was calculated from the ratio of the geometric mean binary and ternary $K_D$ values from independent experiments. [#] Binding capacity is calculated from the ratio of observed to calculated $R_{max}$, reported as arithmetic mean ± arithmetic standard deviation. n.d., not determined.

**Supplementary Table 8:** STAT6 degradation in NHEKs measured by HTRF.

| **VS6-2** | | | | | |
|---|---|---|---|---|---|
| **Time** | **$DC_{50}$ (M)** | | **$D_{max}$ (%)** | | **N** |
| | **Geometric mean** | **GSD** | **Geometric mean** | **GSD** | |
| 17 h | N/A | N/A | 48.7% at 1 µM | 1.2 | 68 |
| 4 h | N/A | N/A | 24.6% at 10 µM | 1.3 | 2 |

| **VS6-3** | | | | | |
|---|---|---|---|---|---|
| **Time** | **$DC_{50}$ (M)** | | **$D_{max}$ (%)** | | **N** |
| | **Geometric mean** | **GSD** | **Geometric mean** | **GSD** | |
| 17 h | 1.38E-08 | 1.4 | 93.2 | 1.1 | 13 |
| 4 h | 2.14E-08 | 1.2 | 84.3 | 1.2 | 4 |

**Supplementary Table 9:** VHL target engagement in live and permeabilized HEK293 cells measured by NanoBRET. Relative Binding Affinity (RBA) = $IC_{50,\text{ live}}$ / $IC_{50,\text{ permeabilized}}$; Availability Index (AI) = ($RBA_{\text{test compound}}$)/ $RBA_{\text{VH101}}$). Each biological replicate was run in 4 technical replicates.

| **VS6-1** | | |
|---|---|---|
| **$IC_{50}$, $I_{max}$ (%)** | | **AI** |
| **Live** | **Permeabilized** | |
| 1.4 µM,<br>60% at 10 µM | 745 nM,<br>73% at 10 µM | 0.8 |
| 1.8 µM,<br>64% at 10 µM | 429 nM,<br>74% at 10 µM | 1.8 |
| **VS6-2** | | |
| **$IC_{50}$, $I_{max}$ (%)** | | **AI** |
| **Live** | **Permeabilized** | |
| 1.4 µM,<br>67% at 10 µM | 330 nM,<br>67% at 10 µM | 1.86 |
| 44.8% at 10 µM | 67% at 10 µM | N/A |

**Supplementary Table 10:** Physicochemical and in vitro ADME properties of **VS6-3**.

| | **VS6-3** |
|---|---|
| **Kin. Sol. (µM)** | 0.1 |
| **Micr. Cl (m/h)** | 14 / 73 µL/min/mg |
| **$LogD_{7.4}$ / TPSA ($Å^2$) / EPSA ($Å^2$) / pKa** | 4.6 / 271 / 102 / 5.3 |

### Extended Data Figures

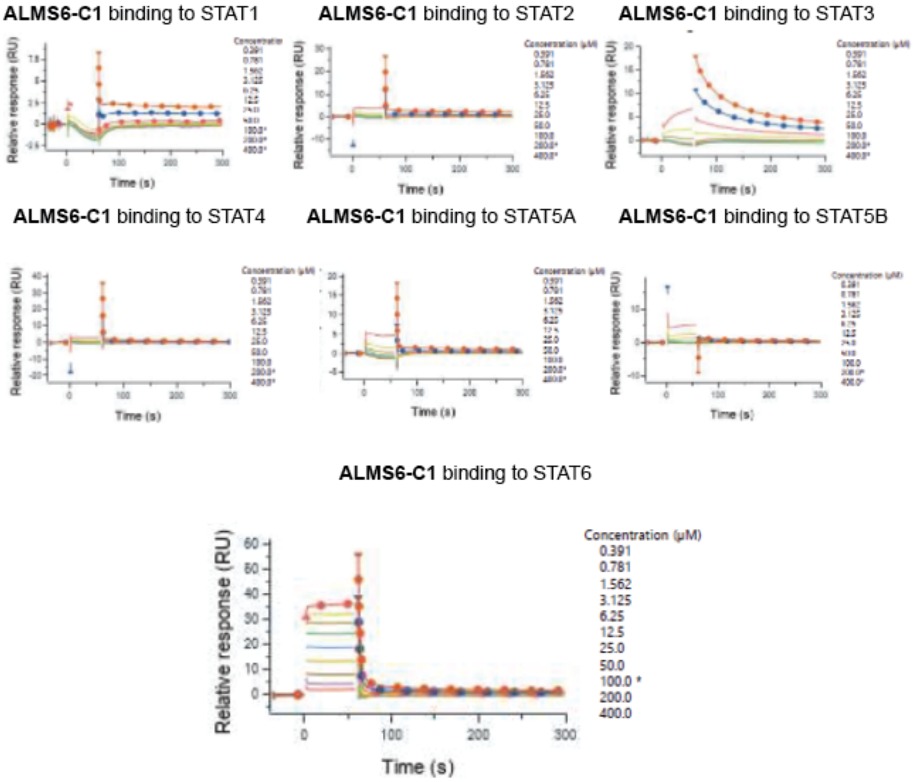


**Extended Data Figure 1: ALM-S6C1** binding across the STAT family. Biotinylated STAT1, STAT2, STAT3, STAT4, STAT5A, STAT5B, and STAT6 were captured on a streptavidin (SA) chip. The SPR sensorgram shows selective binding to STAT6.

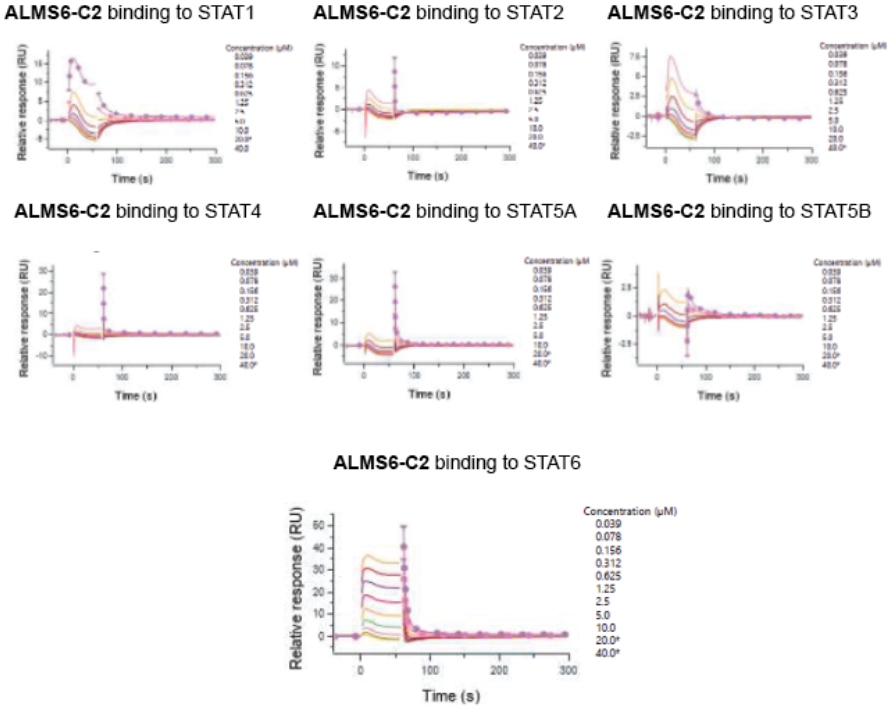


**Extended Data Figure 2:** ALM-S6C2 binding across the STAT family. Biotinylated STAT1, STAT2, STAT3, STAT4, STAT5A, STAT5B, and STAT6 were captured on a streptavidin (SA) chip. The SPR sensorgram shows selective binding of ALM-S6C2 to STAT6.

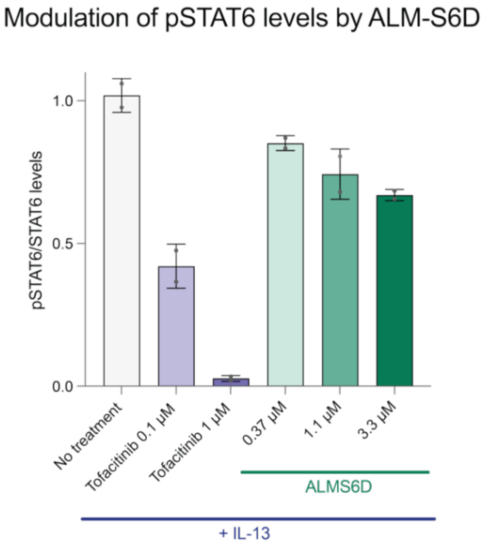


**Extended Data Figure 3:** Effect of **ALM-S6D** on IL-13-induced STAT6 phosphorylation in normal human epidermal keratinocytes (NHEKs). Phosphorylation was measured by capillary immunoassay (JESS; $N = 2$ biological replicates). ALM-S6D partially inhibited phosphorylation compared with the positive control, the JAK inhibitor tofacitinib.

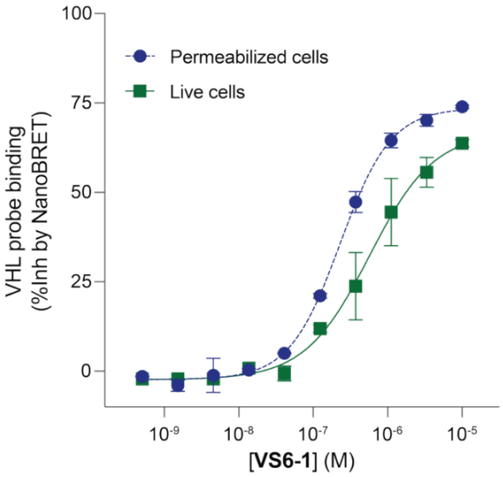


**Extended Data Figure 4:** Assessment of **VS6-1** cell permeability by comparing VHL target engagement in live and permeabilized HEK293 cells using NanoBRET. Representative data from N = 2 biological replicates (see details in Suppl. Table 9). Data points are the mean ± SD of two technical replicates.

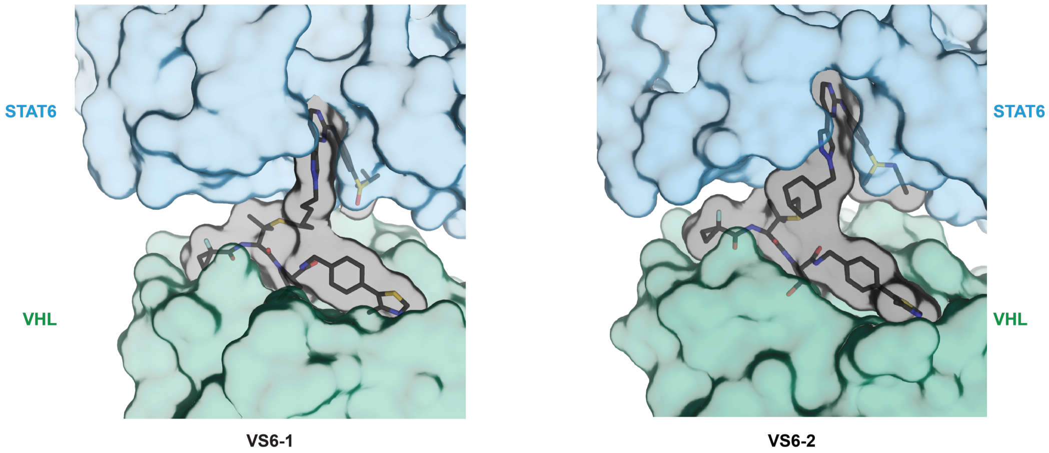


**Extended Data Figure 5:** Surface representations of the **VS6-1** (left) and **VS6-2** (right) binding sites in the respective ternary crystal structures. VHL is shown in green, STAT6 in blue, and the PROTACs in black.

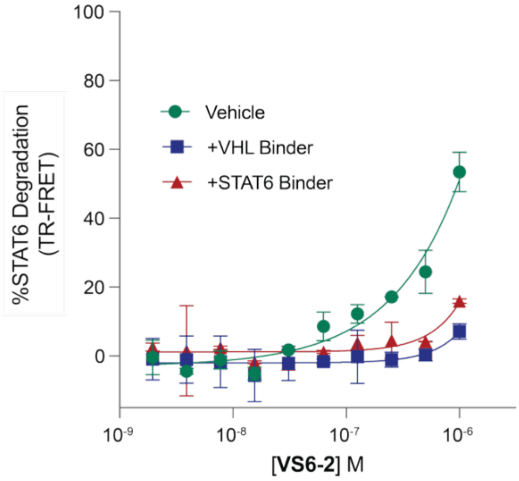


**Extended Data Figure 6:** STAT6 degradation after 17 h of **VS6-2** treatment in NHEKs co-treated with free VHL ligand VH101 (50 μM) or STAT6 binder **ALM-S6D** (10 μM). Representative data from $N = 2$ biological replicates, each run in technical duplicates.

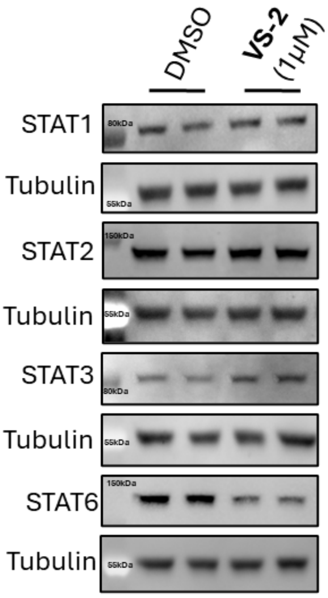

**Extended Data Figure 7:** Selectivity of **VS6-2**-induced degradation across the STAT protein family. NHEKs were treated with 1 µM **VS6-2** for 24 h. STAT4 and STAT5 not assessed because of low expression in those conditions

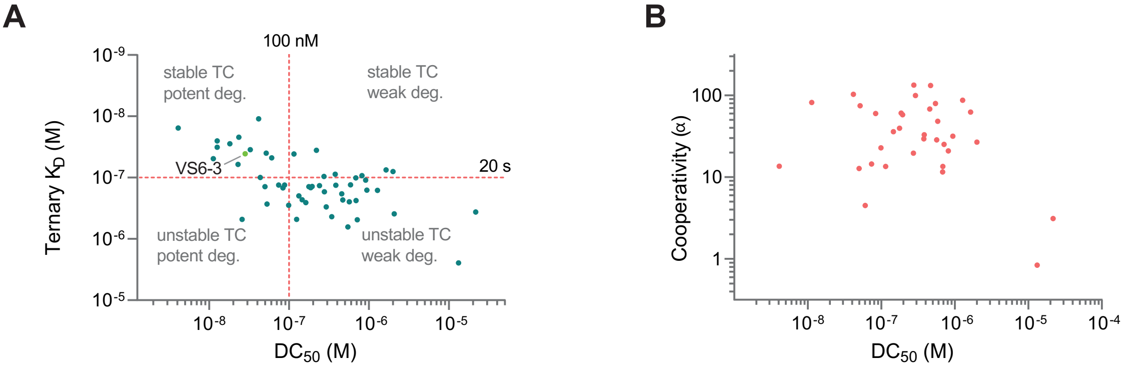



**Extended Data Figure 8:** (A) Across the PROTAC series ($N$ = 53 of 128 compounds with measurable $DC_{50}$ and ternary $K_D$) ternary-complex affinity partitions degradation potency, while (B) cooperativity vs $DC_{50}$ ($N$ = 34) does not display this feature. Ternary $K_D$ and cooperativity measured by SPR and $DC_{50}$ at 17 h measured by TR-FRET in NHEKs.

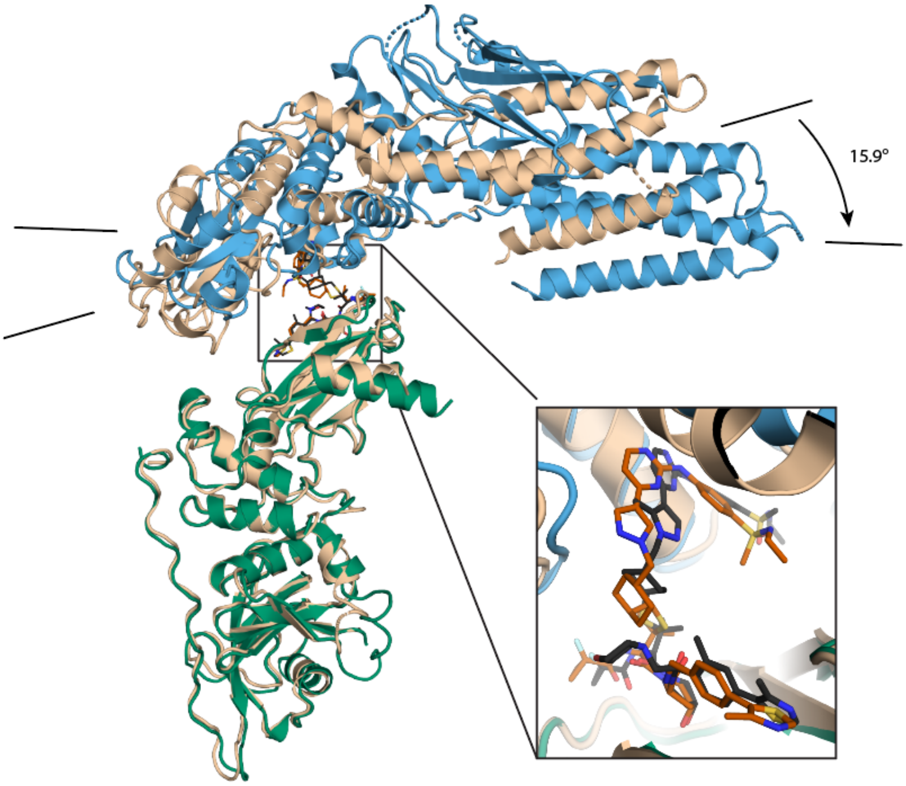



**Extended Data Figure 9:** Overlay of the STAT6·**VS6-2**·VHL–EloC–EloB (VCB) ternary crystal structure (beige) and the cryo-EM model of the STAT6·**VS6-3** ubiquitination complex (VCB in green; STAT6 in blue), aligned on the VCB subcomplex.
The rotation angle of STAT6 was calculated using the Kabsch algorithm (Kabsch W. *Acta Cryst.* **1976**, A32, 922-923)

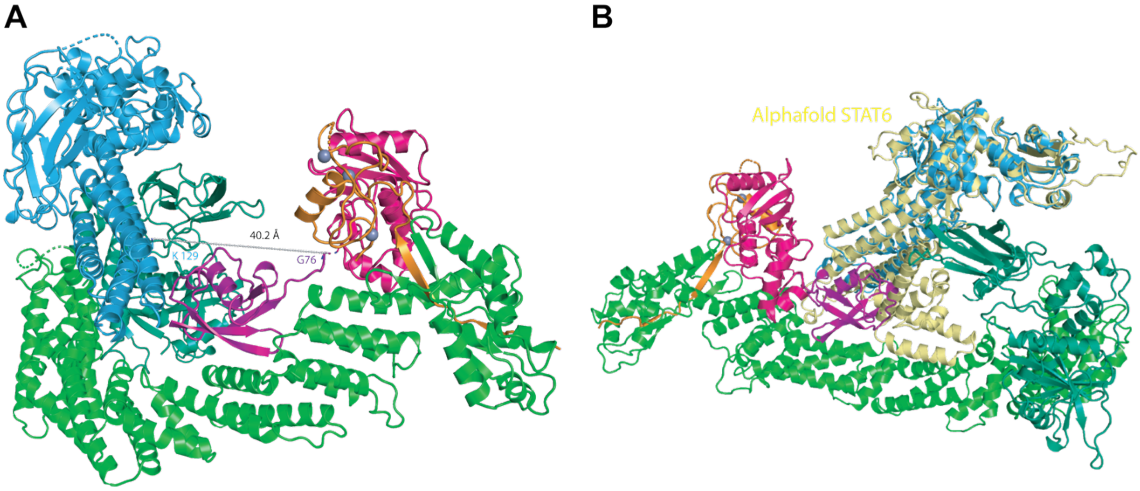


**Extended Data Figure 10:** (A) Cryo-EM model of the STAT6·**VS6-3** ubiquitination complex (VHL–EloC–EloB in green; STAT6 in blue). The closest STAT6 lysine is approximately 40 Å from the Ube2D1 active-site residue. (B) The AlphaFold model predicts that the N-terminal domain omitted from the STAT6 construct extends toward the Ube2D1 active-site residue.

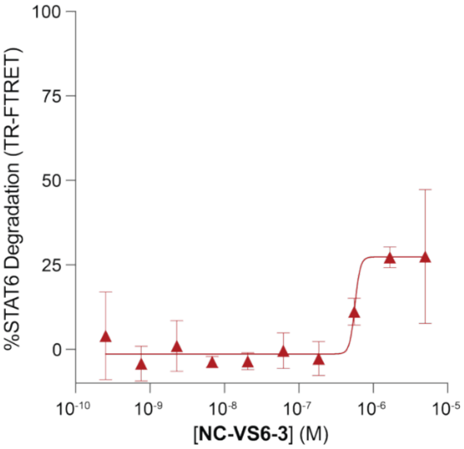


**Extended Data Figure 11:** STAT6 degradation after 17 h of treatment with **NC-VS6-3**, the VHL-inactive diastereoisomer of **VS6-3**, in primary keratinocytes, measured by HTRF. Representative data from $N = 2$ biological replicates, each run in technical duplicate.

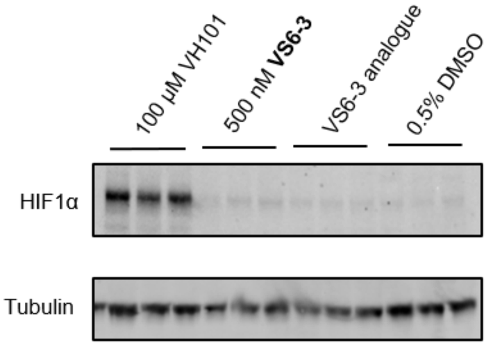


**Extended Data Figure 12:** HIF-1α protein levels in keratinocytes after 6 h of treatment with VH101 (100 µM; positive control), **VS6-3** (500 nM), or vehicle (0.5% DMSO), measured by western blot.

#### Abbreviations:

NHEKs, normal human epidermal keratinocytes; SA, streptavidin; MSA, multiple sequence alignment; cryo-EM, cryo-electron microscopy; ADME, absorption, distribution, metabolism, and excretion; HBD, hydrogen-bond donors; HBA, hydrogen-bond acceptors; TPSA, topological polar surface area; EPSA, experimental polar surface area; Kin. Sol., kinetic solubility; Micr. Cl., microsomal clearance; *N*, number of replicates or observations, as specified; SD, standard deviation; GSD, geometric standard deviation; N/A, not applicable; n.d., not determined; $K_D$, equilibrium dissociation constant; $k_a$, association rate constant; $k_d$, dissociation rate constant; $t_{1/2}$, half-life; α, cooperativity; $R_{max}$, maximum response; RU, response units;
